# The burden paradox of adaptive epidemic control

**DOI:** 10.64898/2026.12.18.775192

**Authors:** WooJoong Kim, Cheol-Min Ghim

**Affiliations:** Department of Physics, Ulsan National Institute of Science and Technology, Ulsan 44919, Korea; Department of Biomedical Engineering, Ulsan National Institute of Science and Technology, Ulsan 44919, Korea; UNIST-Weizmann Center for Adaptive and Living Matter, Ulsan 44919, Korea

**Author notes:** **Data availability** The code and data underlying the manuscript figures are publicly available at https://github.com/WooJoongKim0107/EpiDist_public.jl. **Funding** National Research Foundation of Korea Grants RS-2023-00263411 and RS-2024-00353098, funded by the Ministry of Science and ICT. **Competing interests** The authors declare no competing interests.

## Abstract

Social distancing is an investment that reduces transmission at a social and economic cost. We study a setting in which a public health authority directly supplies part of this investment and individuals decide how much distancing to add at their own expense. The authority commits in advance to a schedule of public investment that maximizes social welfare, anticipating the equilibrium that arises as individuals respond to that schedule. Because public investment can replace private investment one for one at any given time, one might expect optimal public provision to reduce the cost of distancing borne by individuals over the course of an epidemic. Yet across a broad region of the parameter space we examine, optimal public provision increases cumulative private investment relative to laissez-faire. This increase, known as crowding-in, occurs even where cumulative private investment under laissez-faire already exceeds the total investment chosen by a central planner, leaving no shortfall in cumulative investment to fill. To understand why cumulative private investment increases, we scale up public investment proportionally from zero to its optimal level while preserving the shape of the optimal schedule over time. We recompute the equilibrium at each level of provision and decompose the difference in cumulative private investment between laissez-faire and the optimal policy. Our analysis finds that, at nearly every grid point with crowding-in, futility relief makes the largest positive contribution. This effect arises when individuals expect lower infection risk later, making their earlier distancing less likely to merely postpone infection and giving them an incentive to invest more at earlier times. In the computed optimal policies, public investment is concentrated after private distancing ends. If public investment at these later times reduces infection risk, individuals can anticipate this protection and invest more in earlier distancing. Optimal public provision can improve social welfare relative to laissez-faire while increasing the cumulative cost of distancing borne by individuals.

**Author summary:** When public health authorities provide protection against epidemics, people might be expected to do less to protect themselves. We find that this intuition can fail even when public measures are chosen to minimize society’s total costs. In our model, public protection and voluntary distancing work in exactly the same way at any given moment, yet public intervention can increase the total distancing undertaken by individuals. Timing helps make sense of this surprise. Individuals tend to distance earlier in an epidemic, while public protection is concentrated later. By reducing the risk that earlier distancing merely delays infection, anticipated later protection can make private effort more worthwhile. Thus, effective public policy need not lessen individual burdens, and the timing of protection matters.

## Introduction

Social distancing reduces physical contact and slows epidemic spread, but imposes economic, psychological, and social burdens that accumulate over time [1–3]. For individuals, distancing is an investment in reducing infection risk, requiring decisions about how much effort to expend and for how long. Its benefits also extend to others, giving mitigation a public-goods character and individuals an incentive to rely on others’ efforts [4–6]. Public provision might therefore be expected to relieve private burdens, especially when the authority supplies the same mitigation input as individuals and can directly replace their effort. But does this remain true when a welfare-maximizing authority and individuals each account for the other’s choices?

Building on established models of voluntary distancing [7] and optimal policy accounting for private equilibrium responses [8, 9], we examine direct public provision of the same mitigation input that individuals supply voluntarily. The authority commits to a public investment schedule, and individuals respond by choosing plans that balance infection risk against cumulative distancing costs. Their population-average investment and public investment enter Susceptible–Infectious–Recovered transmission dynamics only through their sum. The two inputs are therefore perfect substitutes at each instant: public provision can replace private investment while preserving the same instantaneous mitigation effect. Individuals, however, choose plans over the whole epidemic, accounting for the public schedule and the resulting infection trajectory, so protection at one time can change the value of private effort at another. We therefore examine the timing of optimal public provision together with the cumulative private response.

Under the computed optimum, individuals supply most pre-peak investment, while public provision is concentrated after private distancing ends; the resulting mitigation period is longer than without public intervention in every case examined with nonzero public investment. Optimal public provision also increases cumulative private investment relative to the laissez-faire equilibrium across broad regions of the explored parameter plane. This crowding-in can occur even where laissez-faire investment already exceeds the centralized prescription.

To interpret this crowding-in, we ask whether greater mitigation by others can raise an individual’s cumulative investment despite the contemporaneous incentive to free-ride. Individual re-optimization against prescribed population strategies reveals such complementarity and shows how it depends on the temporal redistribution of infection risk. Only the free-riding contribution links lower infection risk to reduced cumulative investment, and it operates only while the individual is distancing. Lower risk at earlier times allows individuals to carry out more of their planned distancing before infection interrupts it (*interruption relief*). Lower subsequent risk makes earlier distancing more worthwhile by reducing the chance that it merely postpones infection (*futility relief*). In the equilibrium decomposition along the path from laissez-faire to the optimal public schedule, futility relief makes the largest positive contribution to the change in cumulative private investment at nearly every grid point with crowding-in. Early private distancing can defer infections, leaving an “infection debt” for later public provision to address. Anticipated relief from that debt can make earlier distancing more worthwhile, so public support can reinforce the very private effort it might be expected to replace.

## Results

### Formulation of optimal control problem

We model distancing as a costly investment *a*(*t*) that reduces effective interpersonal contact rates. Costs represent disutility from distancing and infection, including economic, health, and social burdens. The population follows modified SIR dynamics [7]:

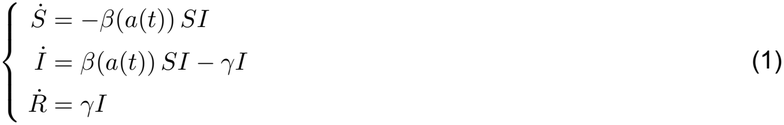

where *S, I*, and *R* are the susceptible, infectious, and recovered fractions, *S* + *I* + *R* = 1, and *γ* is the recovery rate. Numerical calculations use

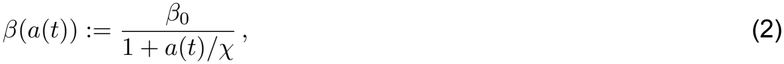

with characteristic investment scale *χ*. Most theoretical analysis requires only a strictly convex, continuously differentiable transmission function, reflecting diminishing returns to distancing.

The authority supplies direct, non-coercive public mitigation *p*(*t*), and individuals supply private investment with population average *v*(*t*):

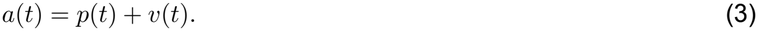

These quantities are per-capita investment rates; we distinguish them from cumulative expenditure where needed. Given *p*(*t*) ≥ 0, each of *N* individuals chooses an investment plan *v*_*i*_(*t*) ≥ 0, followed while susceptible, to minimize

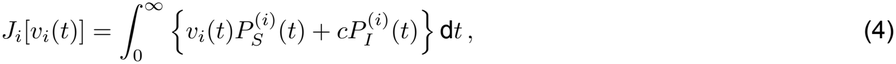

where *c* ≥ 0 is the infection cost per unit time and 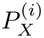 is the probability of occupying compartment *X*. Individual susceptible–infectious dynamics are specified in Methods. Because expenditure is weighted by 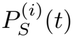, cumulative investment depends on both the investment plan and the probability of remaining susceptible, and can therefore change even when the plan is unchanged. The authority minimizes total societal cost,

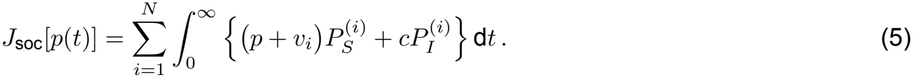

The authority commits to *p*(*t*) before individuals choose their plans. In the mean-field limit *N* → ∞, each individual has negligible influence on the population, and equilibrium requires their common best response to coincide with the population average [10–12]. Thus, individuals optimize against the epidemic trajectory generated by aggregate behavior, while the authority anticipates the equilibrium resulting from its announced policy. The policy problem is nested at three levels: the individual’s best response, the population equilibrium, and the authority’s welfare optimization. Three benchmarks organize the analysis. The *control-only optimum* (CO) minimizes *J*_soc_ with *v*_*i*_ ≡ 0, providing the utilitarian benchmark. The *laissez-faire* (LF) equilibrium has *p* ≡ 0 and individually optimal private investment. The *adaptive optimum* (AO) chooses *p*(*t*) while internalizing the equilibrium private response. Unlike CO, AO allows individuals to adjust their own investment; unlike LF, it permits public provision chosen with that adjustment in view. The optimization problems and solution procedures are summarized in Methods, with further formulation details and derivations in the Supplemental Material, Notes 1, 3, and 4.

Measuring time in units of *γ*^−1^, investment rates (*a, p, v*) and infection cost *c* in units of *χ*, and cumulative costs and investments in units of *χ*/*γ* leaves two parameters: *ℛ*_0_ = *β*_0_/*γ*, the basic reproduction number without mitigation, and the normalized infection cost *c*. We retain the same symbols for the dimensionless quantities throughout.

### Temporal structure of the adaptive optimum

The adaptive optimum combines a broadly shared temporal allocation of private and public investment with a regime-dependent change in the private distancing burden. Figure 1 illustrates these effects in low-transmission/moderate-cost and high-transmission/high-cost settings, relative to the explored ranges *ℛ*_0_ ∈ [1, 15] and *c* ∈ [0, 100].

**Fig 1.**
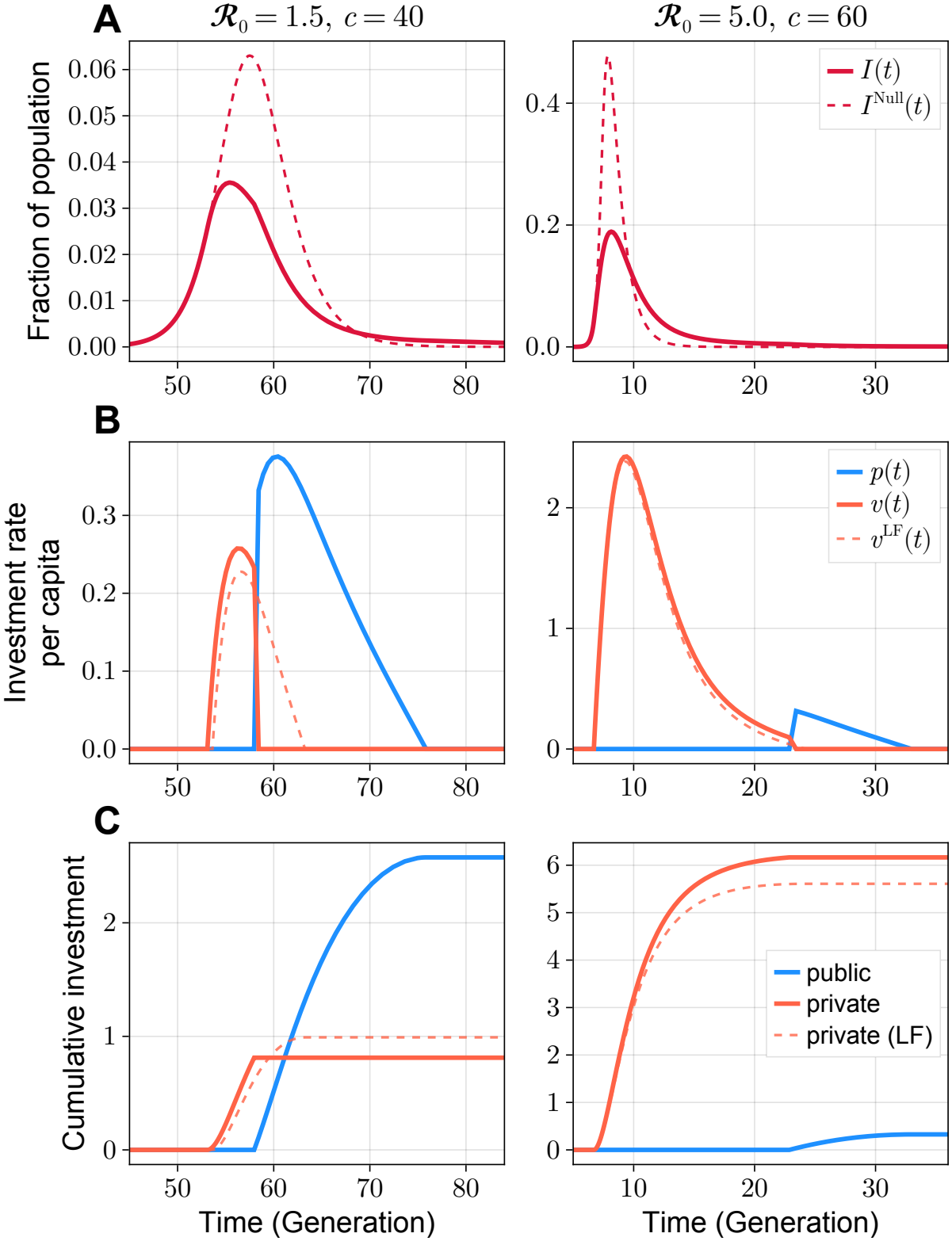
Temporal allocation of investment in two representative trajectories. Left column: low-transmission/moderate-cost regime (*ℛ*_0_, *c*) = (1.5, 40). Right column: high-transmission/high-cost regime (*ℛ*_0_, *c*) = (5, 60). (A) Infectious fraction *I*(*t*) under the adaptive optimum (solid) and under the no-distancing baseline (dashed). (B) Optimal public investment rate *p*(*t*) (solid blue) and the induced private investment rate *v*(*t*) (solid orange). The dashed orange curve is the decentralized laissez-faire benchmark (*p*(*t*) *≡* 0). (C) Corresponding cumulative investments, 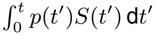 and 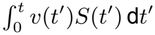, shown using the same color and line conventions. Public investment occupies the final mitigation phase in both cases, while cumulative private investment falls below LF in the left column and rises above it in the right. Time is measured in disease generations, with *t* = 0 defined as the introduction of infection.

Private investment is concentrated earlier in the epidemic, while public investment is concentrated later (Fig 1B). Individuals respond early to rising infection risk, while public provision extends mitigation beyond private distancing. Across the computed grid, distancing lasts longer under AO than under LF whenever public investment occurs (Supplemental Fig S19). This temporal division also appears across the parameter plane (Fig 2). Where distancing begins before the epidemic peak, individuals supply almost all pre-peak investment (panel A). The pre-peak private share measures their contribution as a fraction of the total distancing expenditure accumulated before peak prevalence. Public investment, in turn, is deployed almost entirely after private distancing has ended whenever optimal public investment is nonzero in the computed grid (panel B). These diagnostics, defined in Methods, describe a temporal allocation that emerges from optimization.

**Fig 2.**
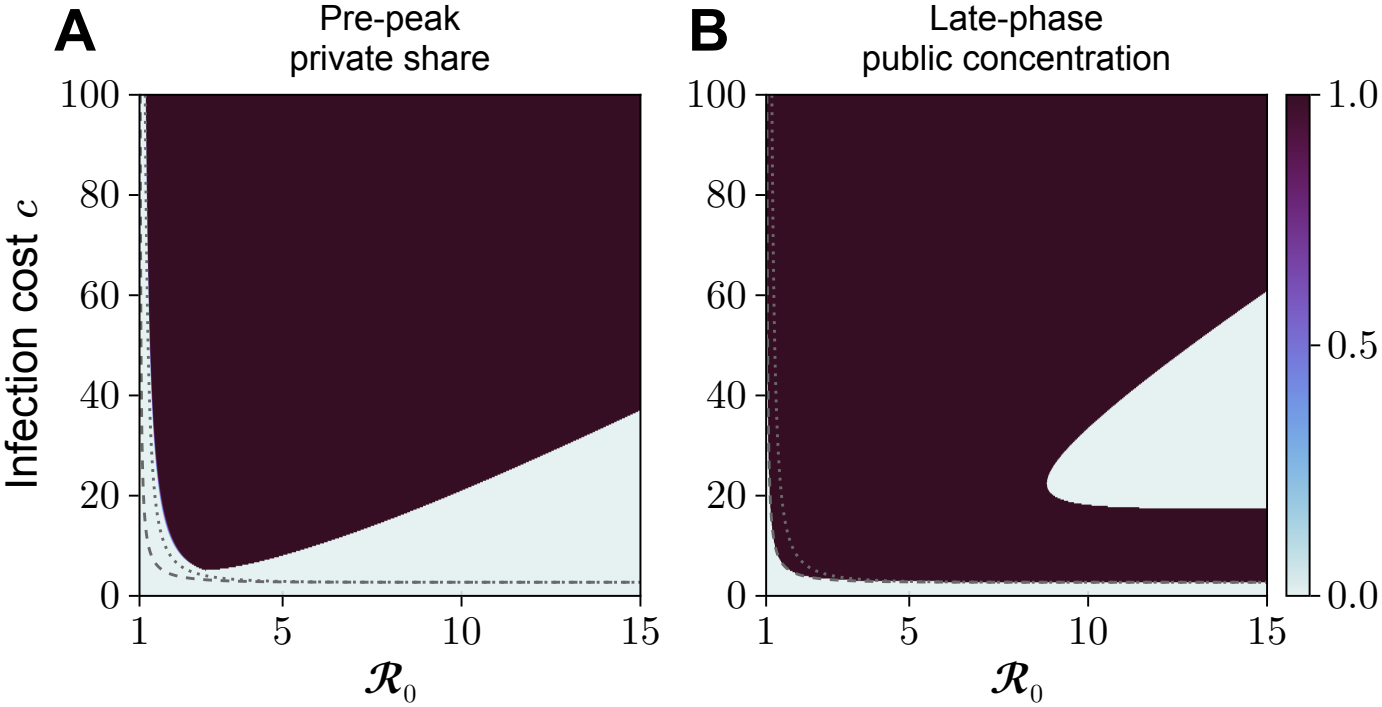
Temporal specialization of private and public effort across the parameter plane. (A) Pre-peak private share: the fraction of distancing accumulated before peak prevalence that individuals, rather than the authority, contribute. (B) Late-phase public concentration: the fraction of cumulative public investment deployed after private distancing has ended. A more conservative measure, using the disappearance of private incentives as the cutoff, also approaches one at high infection cost (Fig S17). In both panels, ratios with a zero denominator are undefined and displayed as zero. Dashed and dotted curves mark the public- and LF private-investment activation boundaries, below which the corresponding investment is zero (Supplemental Note 9D); later heatmaps show the same curves. See Methods for the ratio definitions.

The effect on cumulative private investment nevertheless differs between regimes. At low *ℛ*_0_ and moderate *c*, public provision reduces private investment relative to LF, and joint investment rises mainly through public provision (Fig 1C, left). At high *ℛ*_0_ and high *c*, it instead increases private investment (right). Thus, even with similar temporal allocation, the adaptive optimum can either relieve or add to the private distancing burden.

### Decentralized over-investment and crowding-in

The private response to public provision has different implications depending on whether laissez-faire investment falls below or exceeds the centralized prescription. The public-goods benefit of distancing, together with the instantaneous substitutability of public and private investment, suggests a familiar role for intervention: filling a shortfall in voluntary investment while relieving private burdens. We assess these expectations through two aggregate comparisons.

The LF–CO gap in cumulative joint investment, 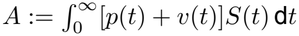, is

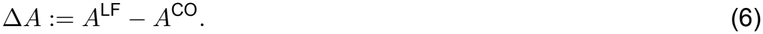

Negative values indicate a shortfall relative to the centralized prescription; positive values indicate an excess. The AO–LF change in cumulative private investment, 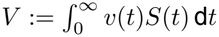, is

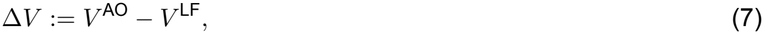

with Δ*V* > 0 denoting crowding-in and Δ*V* < 0 crowding-out.

The first departure concerns the expected shortfall in voluntary investment. Across a non-negligible region of the explored parameter plane, LF investment instead exceeds the centralized prescription (Fig 3B). This over-investment defines Zone 2 and suggests burden relief as the preliminary policy aim; under-investment defines Zone 1 and suggests gap filling. Cases with zero optimal public investment but positive private distancing constitute Zone 3 (Methods).

**Fig 3.**
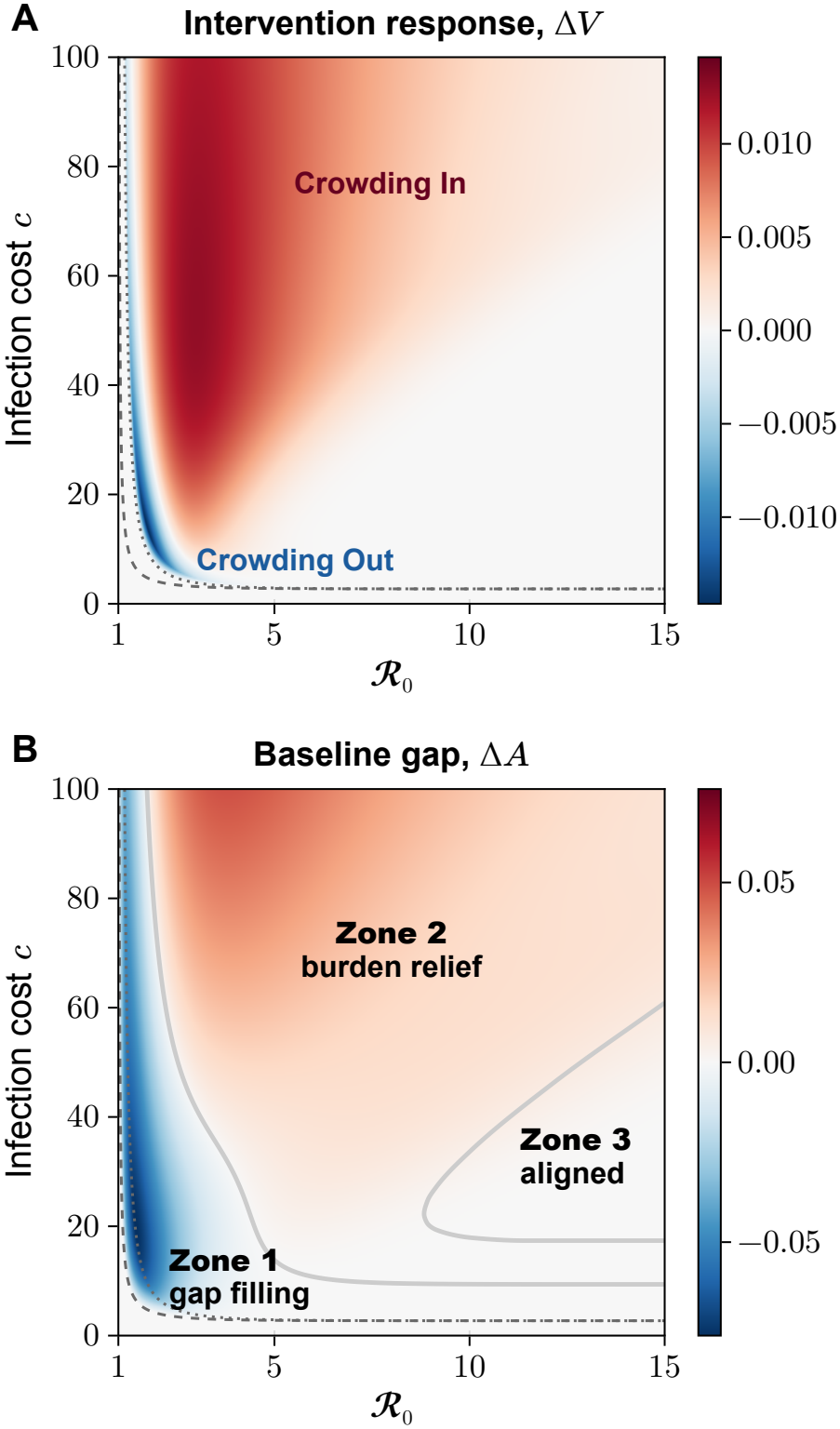
Crowding-in and decentralized over-investment across the parameter plane. (A) Change in cumulative private investment from the laissez-faire equilibrium (LF) to the adaptive optimum (AO), Δ*V* = *V* ^AO^ *− V* ^LF^. Red (Δ*V* > 0) indicates crowding-in, where public provision increases private investment; blue (Δ*V* < 0) indicates crowding-out, where it reduces private investment. (B) Baseline gap in cumulative joint investment between LF and the control-only optimum (CO), Δ*A* = *A*^LF^ *− A*^CO^. Gray curves delimit three regimes for the policy discussion. Zone 1 (Δ*A* < 0, blue) and Zone 2 (Δ*A* > 0, red) distinguish regions where the baseline comparison suggests gap filling and burden relief, respectively, as preliminary policy aims. Zone 3 (aligned) comprises cases where optimal public investment is zero and private distancing remains positive (Methods). Color scales show Δ*V* /*c* (A) and Δ*A*/*c* (B); a value of 0.01 corresponds to the infection cost of 1% of the population. Dashed and dotted curves mark the public- and LF private-investment activation boundaries, respectively, as in Fig 2.

The second departure appears under optimal public provision. Optimal public provision can increase cumulative private investment relative to LF, even among fully rational and self-interested individuals (Fig 3A). This crowding-in is widespread across the explored parameter plane and can occur even where LF investment already exceeds the centralized prescription. Related departures from public-goods predictions have been reported under structurally different epidemic-distancing formulations as well [14–17]. Policy design based on presumed crowding-out can therefore misjudge whether public provision relieves or increases the private distancing burden.

To interpret this result, we ask whether greater mitigation by others can raise an individual’s cumulative investment. The equilibrium comparison does not isolate that response. We therefore let one individual re-optimize against prescribed population trajectories without public provision, then examine how the timing of infection risk shapes the response.

### Two channels of complementarity in cumulative investment

Consider a single individual, the *deviator*, who may re-optimize while the remainder of the population, the *background*, follows a prescribed strategy *ā*(*t*) with cumulative investment 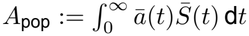. We examine the deviator’s response against two background population strategies, LF and CO. Against an LF-type background (Fig 4A and 4B, insets), the cumulative investment resulting from the deviator’s optimal response, 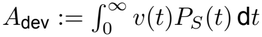, declines overall as *A*_pop_ increases and eventually falls to zero. Against a CO-type background (Fig 4A and 4B), the response initially moves in the same direction but then turns upward. This positive response, which we call *complementarity in cumulative investment*, provides an individual-level counterpart to the crowding-in. The reversal raises a more basic question: why can greater mitigation by others ever lead an individual to take on more distancing?

**Fig 4.**
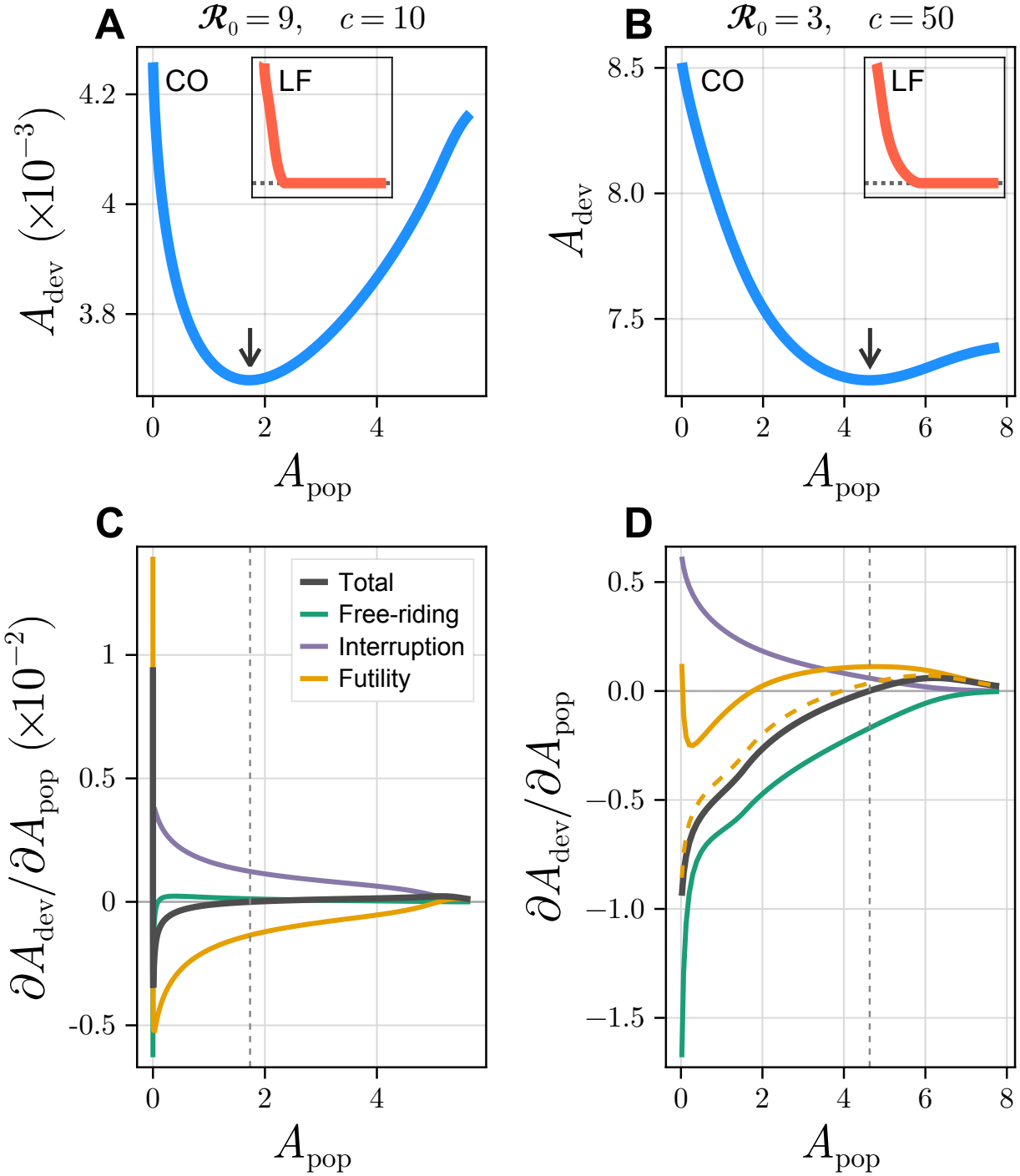
Unilateral-deviation test: complementarity in cumulative investment and its decomposition. Left and right columns show (*R*_0_, *c*) = (9, 10) and (3, 50), respectively. (A and B) A single individual re-optimizes without public provision against prescribed CO background trajectories, generated by varying the background infection cost while keeping the individual’s cost fixed. The horizontal axis reports background cumulative investment *A*_pop_. The deviator’s cumulative investment *A*_dev_ initially declines and then turns upward beyond a threshold (arrows), indicating complementarity. Insets show the corresponding response against an LF background, where *A*_dev_ instead declines overall and eventually falls to zero (horizontal dotted line). (C and D) Decomposition of the response slope *∂A*_dev_/*∂A*_pop_ along the CO background variations in (A) and (B) into free-riding, interruption relief, and futility relief; black gives their total. Vertical dotted lines mark the minima in (A) and (B), where the deviator begins to complement, rather than substitute for, population investment. In (C), interruption relief is the only substantial positive contribution at the reversal. In (D), both interruption and futility relief contribute positively; the dashed orange curve shows the post-distancing component of futility relief, which broadly tracks the total response. Note the differing vertical scales between columns. Related results over broader parameter ranges are shown in figs. S8–S11 and S15–S16.

To understand this reversal, we ask how a small change in background prevalence at each time affects the deviator’s optimal cumulative investment. The resulting functional derivative separates the response into three contributions (Methods, Eq. (20)). The familiar *free-riding* contribution captures the reduction in planned investment when contemporaneous infection risk falls and is the only contribution through which lower prevalence can reduce cumulative investment. Distancing, however, links effort at one time to infection risk at others. If infection arrives before a later part of the distancing plan is reached, that future effort is lost; lower earlier risk allows the individual to remain susceptible and carry out more of the same plan (*interruption relief*). Conversely, lower subsequent risk reduces the chance that earlier effort merely delays rather than averts infection, making that effort more worthwhile and strengthening earlier planned investment (*futility relief*). These contributions differ in their temporal reach: free-riding operates only while the deviator is distancing. Outside this period, a reduction in infection risk acts through interruption relief alone before distancing begins, and through futility relief alone after it ends.

Integrating these time-resolved contributions over the prevalence changes generated along each background variation gives the response-slope decomposition in Fig 4C and 4D. At (*ℛ*_0_, *c*) = (9, 10), interruption relief is the only substantial positive contribution at the reversal. In this high-*ℛ*_0_ example, infection spreads rapidly and can foreclose planned effort; background mitigation reduces this interruption and allows more of the plan to be realized. At (*ℛ*_0_, *c*) = (3, 50), both interruption and futility relief contribute positively at the reversal. The total response broadly tracks the post-distancing component of futility relief, suggesting that the other contributions largely cancel one another. This component reflects how lower infection risk after distancing ends makes earlier effort less likely to result merely in delayed infection.

Whether mitigation reinforces private effort therefore depends on how it reshapes infection risk over time. We next examine these changes under LF and CO, both to interpret the contrasting individual responses and to inform our reading of the optimal policy.

### Temporal displacement of infection risk

Voluntary distancing and centralized mitigation reshape epidemic timing differently. As infection cost *c* rises, peak prevalence declines sharply under LF but only modestly under CO (Supplemental Fig S5). Under LF, however, much of the infection avoided around the peak is deferred.

To track how stronger distancing redistributes infection risk over time, we examine the cost sensitivity of the infectious trajectory at fixed *ℛ*_0_,

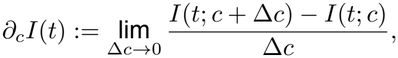

together with the corresponding sensitivity *∂*_*c*_*S*(*t*) (Fig 5; Methods). Under LF, the strongly negative prevalence sensitivity near the peak reflects greater investment and stronger peak suppression as infection cost rises. The infections suppressed around the peak are displaced later in time, producing a positive prevalence response that becomes particularly pronounced after population distancing ends (panel A). By contrast, the corresponding prevalence response under CO is only weakly positive or remains negative (panel B). The consequence is visible in *∂*_*c*_*S*(*t*): stronger distancing under LF initially preserves substantially more susceptibles, but much of this additional susceptible population is subsequently eroded as deferred infections occur (panel C). By the end of the epidemic, only a similar marginal reduction in final epidemic size remains under LF and CO, as indicated by *∂*_*c*_*S*(∞). Thus, much of the additional susceptible population preserved by LF during distancing reflects delayed rather than prevented infection.

**Fig 5.**
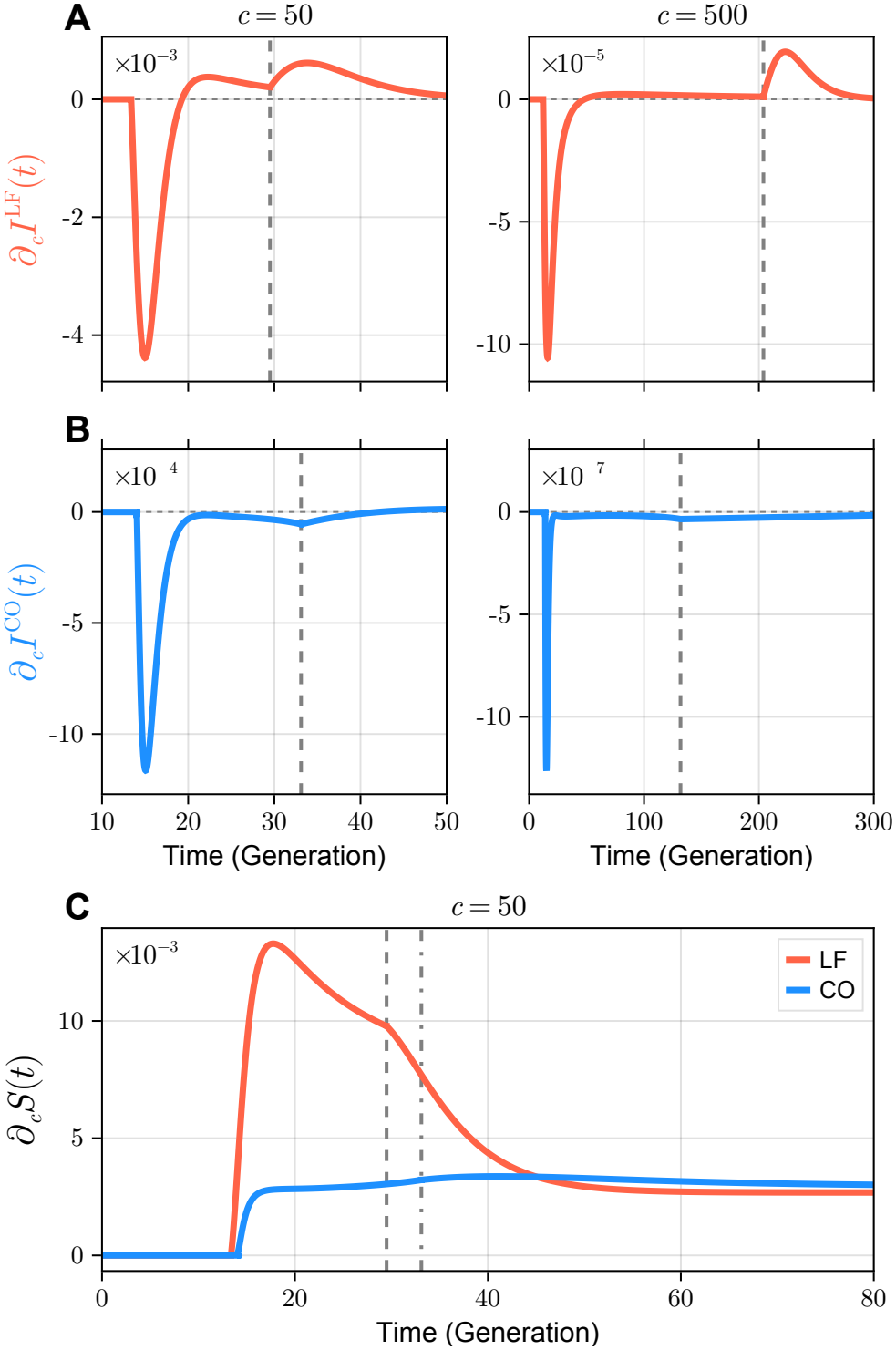
Temporal displacement of infection risk under LF and CO. (A and B) Cost sensitivity *∂*_*c*_*I*(*t*) under LF and CO, respectively, at *ℛ*_0_ = 3, with *c* = 50 (left) and 500 (right). Vertical dashed lines mark the termination of population distancing in each benchmark. Under LF, the sensitivity is negative around the epidemic peak and becomes positive later, showing a temporal displacement of infections, with a pronounced positive response after distancing ends. Under CO, it stays negative or only weakly positive, indicating weaker temporal displacement. (C) Cost sensitivity *∂*_*c*_*S*(*t*) at *ℛ*_0_ = 3 and *c* = 50; dashed and dash-dot vertical gray lines mark the termination of distancing under LF and CO, respectively. Although the asymptotic sensitivities are similar, the transient responses differ markedly: under LF, a higher infection cost initially preserves substantially more susceptibles, but much of this gain is subsequently lost as deferred infections occur; under CO, the gain is smaller and undergoes much less subsequent decline. See Methods and Supplemental Note 5D for how these sensitivities are computed. Parameter-plane comparisons of rebound size and temporal displacement are provided in Supplemental Note 12A and figs. S6–S7.

These timing differences help explain why the deviator’s response to greater population investment differs between LF and CO backgrounds (Fig 4). Greater background investment lowers infection risk around the peak, contributing to free-riding while the deviator is distancing. In the LF examples shown, greater background investment raises infection risk after the deviator’s own distancing has ended, especially after population distancing ends. This deferred risk reinforces substitution through the futility contribution, whereas the corresponding risk reduction in the CO trajectories strengthens earlier effort and can support complementarity. The broader parameter comparisons are consistent with this reading: the post-distancing contribution is generally negative under LF, whereas under CO it can take either sign (Supplemental Figs. S15 and S16).

AO’s predominantly private pre-peak mitigation is consistent with the stronger peak suppression observed under LF than CO in the preceding comparison (Supplemental Fig S5). Such private distancing can suppress the peak while deferring infections to later times, leaving unresolved risk that, from the authority’s perspective, represents an *infection debt* (Fig 5). Reducing this burden gives the authority a reason to extend mitigation beyond private effort, offering a reading of AO’s late concentration of public provision (Fig 2). Anticipated protection against this later risk can in turn strengthen earlier private effort through futility relief (Fig 4D), a mechanism that contributes to crowding-in under AO (Fig 3A).

To quantify this contribution, we vary a single multiplier *η* on the optimal public investment schedule and recompute the Nash equilibrium along the path from LF (*η* = 0) to AO (*η* = 1). At each value of *η*, we separate the response of cumulative private investment to a marginal increase in *η* into four channels (interruption relief, free-riding, futility relief, and direct substitution), then integrate each channel’s contribution along the path. Across the 555,800-point grid, futility relief makes the largest positive contribution at 407,463 of the 407,526 crowding-in points (Fig 6A). When futility relief is split at the end of private distancing in each equilibrium, the component associated with changes in public investment and equilibrium prevalence after that point still makes the largest positive contribution at 390,122 of these points (95.73%) (Fig 6B). The predominance of the post-distancing component supports the interpretation that lower anticipated infection risk after private distancing ends reinforces earlier private effort under AO. Where private investment falls, direct substitution is most often the largest negative contribution, with free-riding dominant in part of the crowding-out region (Fig 6A).

**Fig 6.**
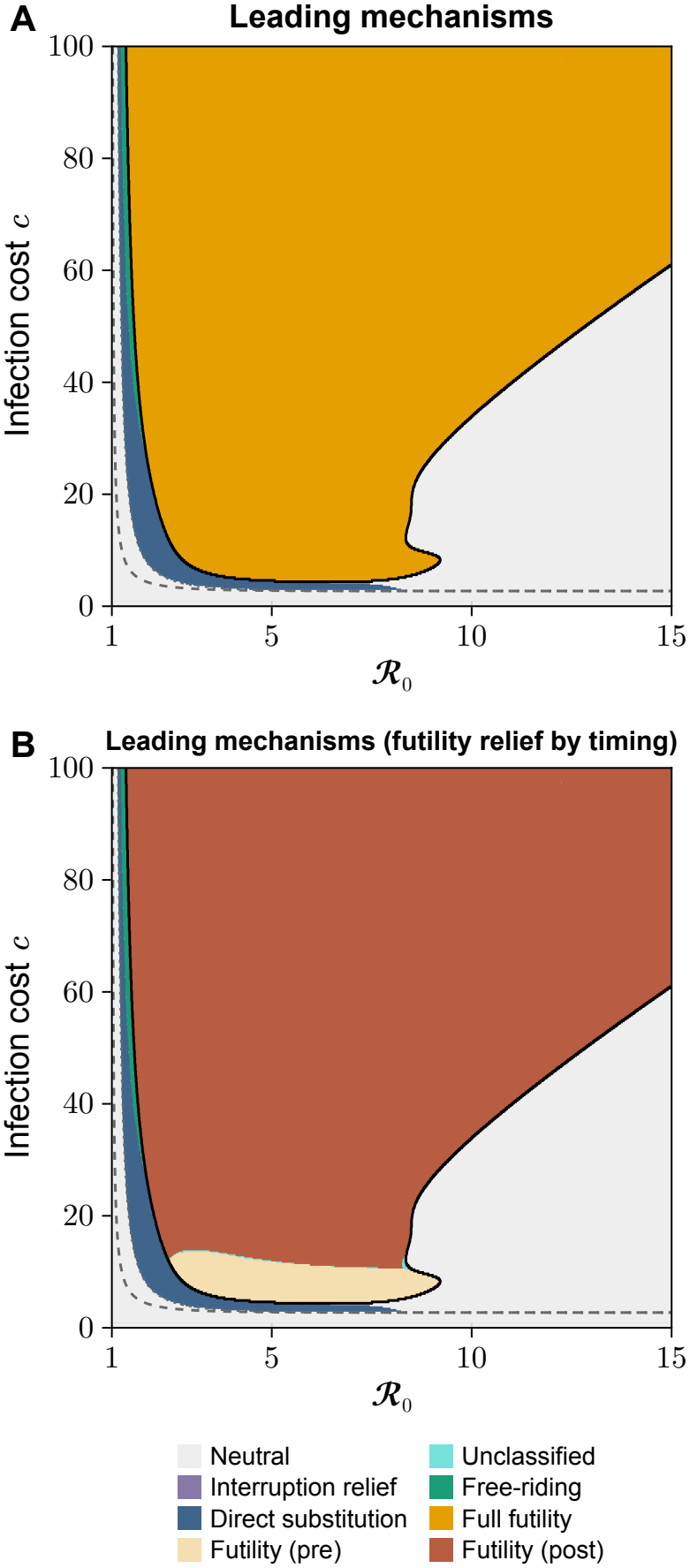
Largest contribution in the direction of the AO–LF change in cumulative private investment. Colors identify the largest positive contribution at crowding-in points and the most negative contribution at crowding-out points. Heatmaps follow the plotting conventions of Fig 3. The black contour marks the boundary of the crowding-in region. (A) Comparison among interruption relief, free-riding, direct substitution, and total futility relief. (B) The same comparison with futility relief split according to whether changes in public investment and equilibrium prevalence occur before or after private distancing ends in the corresponding equilibrium. Neutral denotes negligible net change. Of the 555,800 grid points, 106 in (A) and 460 in (B) are unclassified because no dominant channel was assigned despite a non-neutral net change (Methods).

### Regime-dependent policy objectives, welfare gains, and timing

The scope for welfare improvement and private burden relief differs across the three policy zones introduced above. Figure 7 compares the price of anarchy, 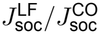, with residual inefficiency under AO, 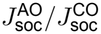, and the optimal public investment. Unity denotes CO-level efficiency for both ratios.

**Fig 7.**
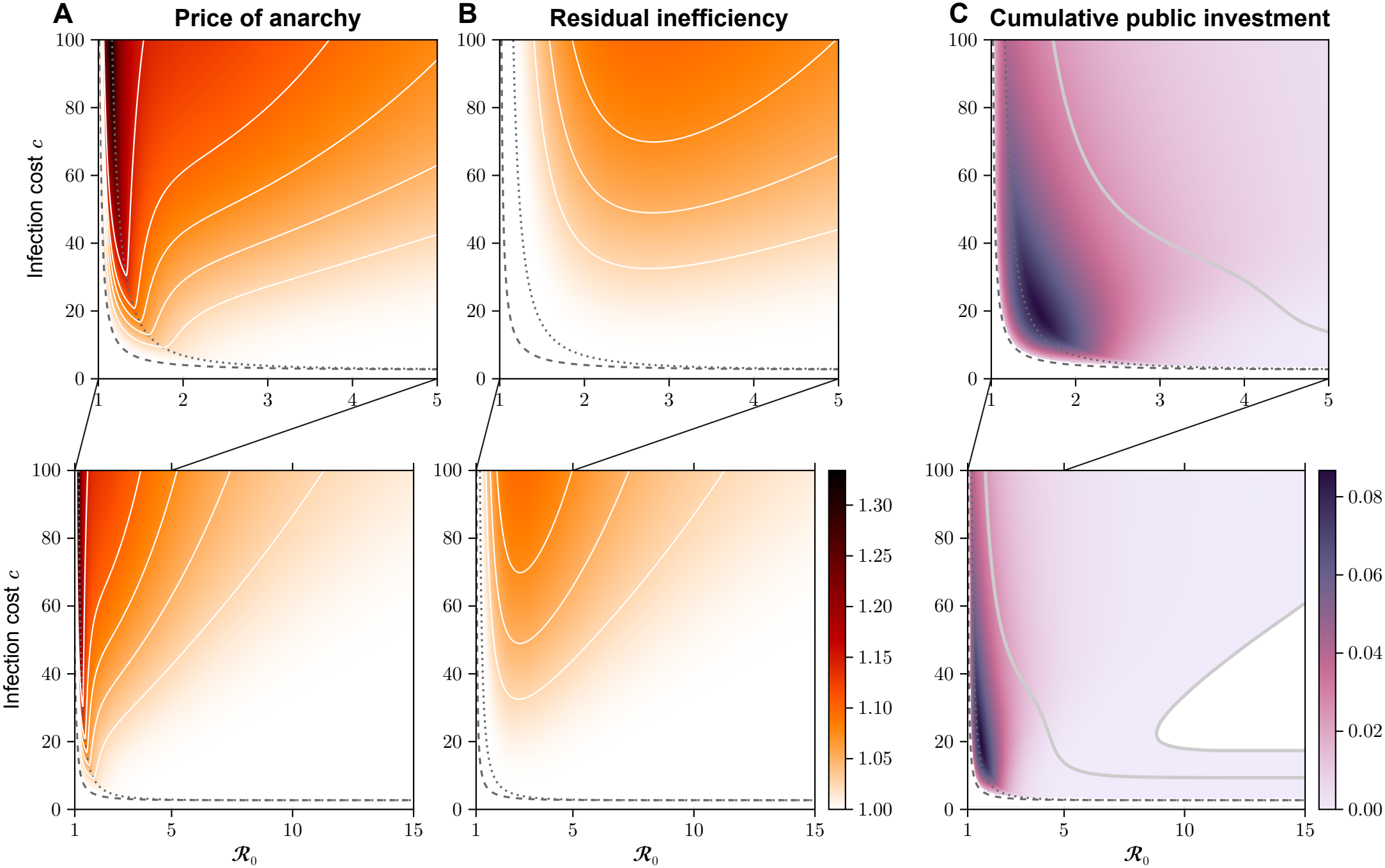
Welfare leverage of adaptive intervention. (A) Price of anarchy without intervention, 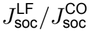. (B) Residual inefficiency under adaptive intervention, 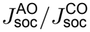. (C) Optimal cumulative public investment normalized by the infection cost, 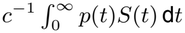 White in panel C denotes exactly zero public investment. In each column, the upper plot enlarges the *ℛ*_0_ *≤* 5 region of the lower plot. A shared color scale in (A) and (B) enables direct comparison of inefficiency before and after intervention. Consistent with the regime classification in Fig 3B, high price of anarchy in Zone 1 is largely eliminated by adaptive control, coinciding with the largest public investment. Zone 2 retains non-negligible residual inefficiency despite limited public spending. Heatmaps follow the plotting conventions of Fig 3.

In Zone 1, the largest price of anarchy accompanies an investment shortfall relative to CO, suggesting substantial scope for corrective public provision (Fig 7A). Cumulative public investment is correspondingly largest here (panel C, normalized by *c*), and intervention recovers much of the welfare loss, bringing residual inefficiency close to unity across much of the zone (panel B). The cumulative shortfall does not, however, imply a shortfall at every stage: pre-peak mitigation remains predominantly private wherever it occurs, while public effort is concentrated after private distancing ends (Fig 2A and 2B). Substantial welfare correction thus coexists with predominantly private peak mitigation.

In Zone 2, LF investment already exceeds the CO benchmark, suggesting limited scope for welfare improvement through simply adding mitigation. Public provision could nevertheless replace private effort and transfer part of the distancing burden to the authority. Yet AO can increase that burden through crowding-in (Fig 3A). The preceding interpretation suggests a tension: public provision can address the infection debt, but anticipated protection can induce still more private effort where investment is already excessive. This tension offers a reading of the small total public investment (Fig 7C), much of which is supplied after even the private incentive to distance has vanished at high *c* (Supplemental Fig S17). The substantial inefficiency remaining under AO is consistent with this limited scope for correction (Fig 7B).

In Zone 3, the authority does best by leaving private distancing to the population without public provision, so the selected outcome is LF. LF and CO are nearly aligned, with even CO achieving little cost reduction relative to no distancing baseline (Supplemental Fig S18). Rapid transmission can interrupt planned distancing while realized effort may mainly delay infection, limiting its benefit. These comparisons suggest that the small investment gap and price of anarchy near unity reflect limited benefit from distancing itself, rather than a large mitigation benefit already secured by voluntary action. Representative outcomes are summarized in Supplemental Table S2.

Both the public-goods benefit of prevention and the perfect instantaneous substitutability of public and private investment make crowding-out a natural expectation. Yet welfare gains from optimal public provision can come with a greater private distancing burden.

## Discussion

This study characterizes welfare-optimal public mitigation when rational private response is part of the optimization problem. The adaptive optimum combines predominantly private pre-peak mitigation with late public provision, yet public support can increase cumulative private investment. These features coexist across broad regions of the explored parameter plane, while welfare gains and public spending vary across regimes. Welfare improvement under optimal intervention need not be accompanied by relief from private distancing burdens. In the under-investment regime, substantial welfare correction still leaves individuals supplying most pre-peak mitigation; in the over-investment regime, intervention can increase private investment further.

The individual-level analysis helps interpret this structure by separating contemporaneous free-riding from the effects of infection risk at other times. Mitigation by others can preserve the opportunity to carry out planned distancing and reduce the chance that earlier effort merely delays infection. Both contributions can support complementarity in cumulative investment. Of the two mechanisms, futility relief contributes more to crowding-in along the AO–LF policy path, providing the largest positive contribution among all channels at nearly every crowding-in point (Fig 6A). Its post-distancing component usually leads even when counted separately (Fig 6B), consistent with anticipated protection later in the epidemic strengthening earlier private effort.

Previous epidemic-distancing studies have shown that decentralized investment can exceed the social optimum through intertemporal incentives [14, 15], that individual decisions can be strategic complements under particular contact technologies [18, 19], and that public action can crowd in private prevention under other epidemic formulations [16, 17]. These findings motivate policy analysis that accounts for private responses, as in hierarchical models where authorities anticipate rational private behavior [8, 9]. Within this policy framework, we examine direct public provision of the same mitigation input that individuals supply voluntarily. This allows us to ask whether welfare-optimal provision replaces or increases cumulative private investment when the two inputs are perfect substitutes at each instant, and to interpret that response through the timing of infection risk. The free-riding incentive remains present, but it alone does not determine the response once actions at different times are coupled through the anticipated epidemic trajectory.

The results concern homogeneous, fully informed individuals facing symmetric costs and the same public and private mitigation technology. The temporal mechanisms also depend on how future costs and infection states enter decisions. With no discounting and costs evaluated over the whole epidemic, merely delaying infection does not reduce its expected cost. Discounting or excluding costs beyond an evaluation horizon would give delay a value of its own and could reduce the dependence of earlier effort on later infection avoidance. Individuals also recognize infection immediately and cease private distancing; delayed recognition would separate infection from the cessation of expenditure, potentially changing the temporal structure of the investment response. At the policy level, the authority can commit to its announced schedule, so the credibility of later protection is relevant to its anticipated effect on earlier effort. These results address aggregate efficiency and private burden under direct public provision; investment above the centralized benchmark does not rule out other grounds for intervention.

For costly actions whose benefits depend on an evolving future state, anticipated public protection can change the value of effort undertaken earlier. Policy design must therefore consider how its timing reshapes private incentives as well as infection risk. In the present model, welfare-optimal public provision can increase cumulative private investment even though the public-goods benefit of prevention and instantaneous substitutability suggest crowding-out.

## Methods

For the CO and individual optimization problems, admissible investment strategies are nonnegative, piecewise continuous, and have finite cumulative level over the relevant time interval. For AO, we allow nonnegative measurable public investment with 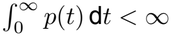, as in Supplemental Note 4A. We denote the admissible class for each problem by *A*.

All optimization problems below are posed on an infinite horizon to avoid an externally imposed terminal time influencing the optimal strategy. Finite-horizon transversality conditions do not automatically extend to this setting [20–22]. Finite termination of optimal investment permits equivalent formulations with a free terminal time and a terminal cost accounting for all subsequent infection costs. We use these formulations to derive the asymptotic boundary conditions for the infinite-horizon problems (Supplemental Notes 2–7). The boundary value problems use *S*(0) = 1 − *ε* and *I*(0) = *ε*, with *ε* = 10^−13^.

### Control-only optimum

The public authority chooses an admissible public investment *p* ∈ *A* to minimize the cumulative social cost

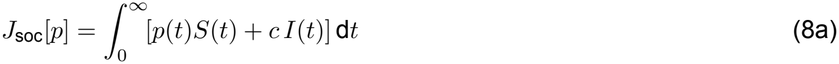

subject to

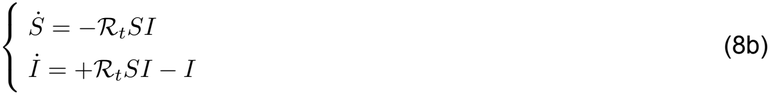

with *ℛ*_*t*_ = *ℛ*_0_/(1 + *p*(*t*)). Applying Pontryagin’s maximum principle (PMP), we introduce costates *λ*_*S*_ and *λ*_*I*_ and write Φ = (*λ*_*I*_ − *λ*_*S*_)*I*. The optimal policy is therefore

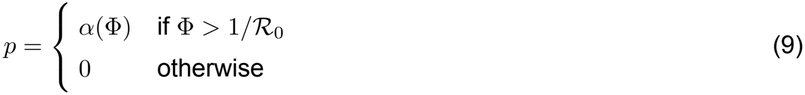

where *α*(Φ) := (*ℛ*′)^−1^(−1/Φ), with prime denoting the derivative with respect to *p*.

The optimal trajectory therefore satisfies

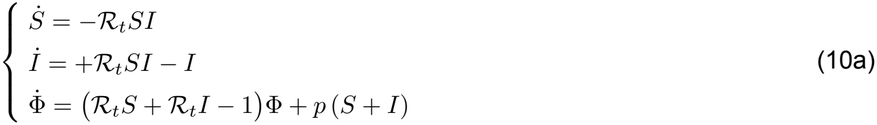

with boundary conditions

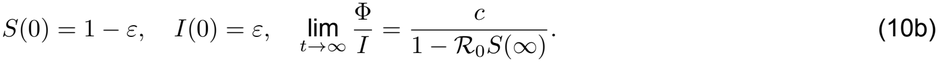

The derivation is given in Supplemental Note 2.

For given parameter values, we denote the optimal public investment profile by *p* = CO[*ℛ*_0_, *c*]. The public investment activation boundary is given in Supplemental Note 9D.

### Rational population response under public investment

Let 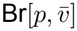 denote the best response of a representative individual when the population follows the average strategy 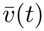 under a prescribed public investment profile *p*(*t*). Given (*ℛ*_0_, *c*) and admissible profiles *p*, 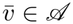, the representative agent chooses an admissible control *v* ∈ *A* to minimize

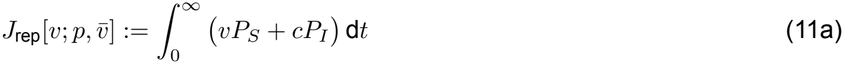

subject to

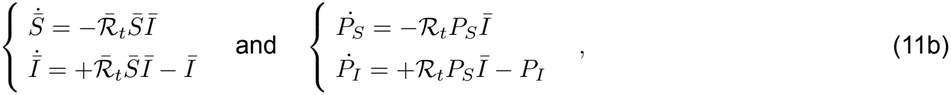

where 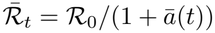 and *ℛ*_*t*_ = *ℛ*_0_/(1 + *a*(*t*)). The population’s joint investment 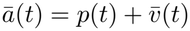 drives the aggregate dynamics 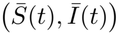, whereas the representative individual’s joint investment *a*(*t*) = *p*(*t*) + *v*(*t*) drives the individual-level state probabilities (*P*_*S*_(*t*), *P*_*I*_(*t*)). Writing *q* = *q*_*I*_ − *q*_*S*_, where *q*_*X*_ is the costate associated with *P*_*X*_ , gives *q*_*I*_ ≡ *c* and *φ* = *qĪ*. A Nash equilibrium under public investment is reached when the representative best response coincides with the population strategy: given *p*(*t*), we seek *v*(*t*) by satisfying

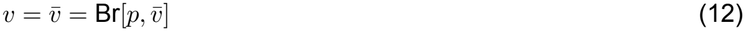

subject to Eq. (11b). At equilibrium the representative individual and the population follow the same strategy, so *a* ≡ *ā*, 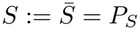, and *I* := *Ī* = *P*_*I*_ . The equilibrium conditions then reduce to the boundary value problem

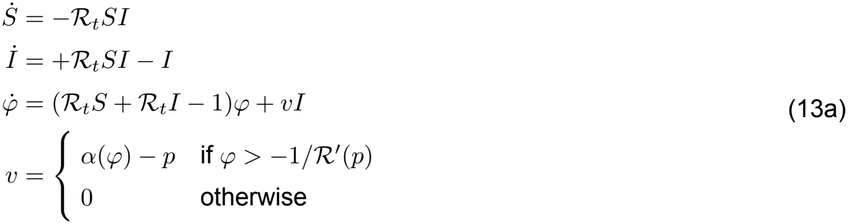

with boundary conditions

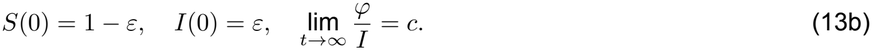

The derivation is given in Supplemental Note 3.

In the special case of *p* ≡ 0, the model recovers the voluntary-distancing setting of Reluga [7], giving the LF equilibrium. We denote the corresponding equilibrium strategy by *v* = LF[*ℛ*_0_, *c*]. Its activation boundary is given in Supplemental Note 9D.

### Unilateral-deviation analysis

For a prescribed population trajectory, the deviator solves the representative-individual best-response problem with *p* ≡ 0, without imposing the equilibrium condition. In Fig 4, the background follows either 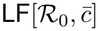 or 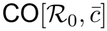; varying 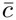 changes its cumulative investment. We use 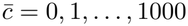 for panels A and B and 0, 1, … , 700 for the insets, since the deviator’s optimal investment is already zero beyond the latter range.

### Adaptive optimum

We now determine the optimal public investment policy while internalizing the follower-side equilibrium response characterized by Eq. (13). The public authority chooses *p*(*t*) while accounting for the endogenous voluntary response *v*(*t*) generated by the population. Formally, the *adaptive optimum (AO) problem* seeks an admissible control *p* ∈ *A* that minimizes 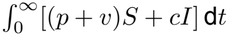 subject to the equilibrium dynamics Eq. (13).

The private response makes the AO dynamics nonsmooth at the boundary between positive and zero private investment. We therefore apply the nonsmooth PMP [23] to the equivalent finite-horizon problem with free terminal time, obtaining the adjoint inclusion and the vanishing Hamiltonian (Supplemental Notes 4 and 8). Abnormal PMP extremals are represented by the LF benchmark, so the following equations characterize the normal case (Supplemental Note 4F).

We express the resulting conditions in terms of Φ = (*λ*_*I*_ − *λ*_*S*_)*I, k* = *λ*_*q*_/*S*, and *F* = Φ + *kφ*, where *λ*_*q*_ is the costate associated with *q*. Because *q*(0) is free, initial transversality gives *k*(0) = 0, and the PMP conditions imply *k*(*t*) ≤ 0. The public investment rule uses the threshold

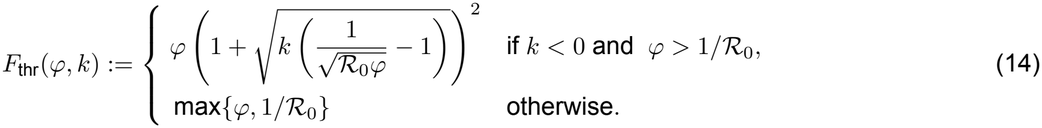

AO candidates satisfy the following reduced equations almost everywhere (Supplemental Note 9A.2):

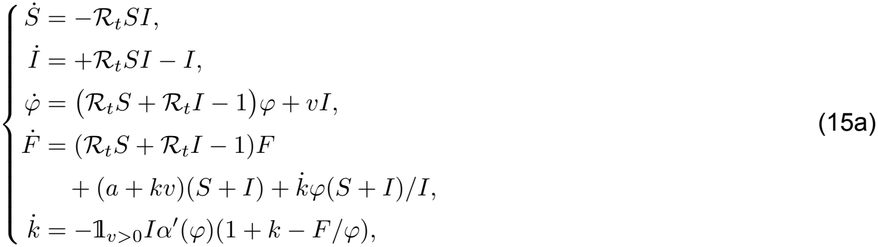

with public investment and the private response specified by

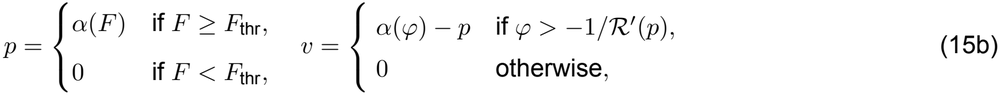

and boundary conditions

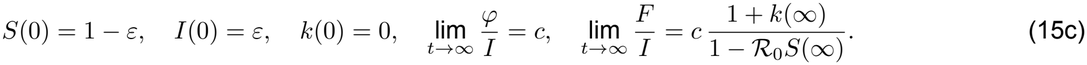

On the switching surface *F* = *F*_thr_ with *k* < 0 and *φ* > 1/*ℛ*_0_, either minimizing control gives the same trajectory and objective, so we choose *p* = *α*(*F*) there (Supplemental Note 9A.4).

We solve the BVP by forward shooting in the two initial arguments *q*(0) and *F* (0)/*I*(0), retaining solutions that satisfy both endpoint conditions. We select the lowest societal cost among these candidates and LF. Numerical ODE integration is restricted to the active-distancing interval, while the preceding and subsequent zero-distancing segments are propagated analytically using the SIR invariants. The shooting method is described in Supplemental Note 10.

Interpretations of the reduced variables and the infection-cost parameter are provided in Supplemental Note 11.

### Pre-peak private share and late-phase concentration

The *pre-peak private share* is the fraction of cumulative distancing before peak prevalence, *t*_*p*_ := arg max_*t*_ *I*(*t*), supplied by private effort:

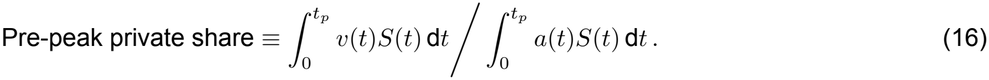

The *late-phase concentration* is the fraction of cumulative public investment deployed after private distancing ends:

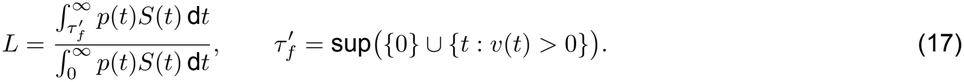

A conservative cutoff instead uses *τ*_*f*_ := min_*τ*_ {*τ* : *φ*(*t*) ≤ 1/*ℛ*_0_ for all *t* ≥ *τ* }, excluding periods when private incentives persist but public provision fully substitutes for private effort (Supplemental Fig S17). For both diagnostics, ratios with zero denominators are undefined and displayed as 0 in Fig 2.

### Construction of zone boundaries

The zone boundaries in Figs. 3B and 7C were constructed as a partition of the computed (*ℛ*_0_, *c*) grid. At each grid point, we identify whether the selected AO policy has zero cumulative public investment, *P* = 0, and positive private investment, *V* > 0. These points are assigned to Zone 3, where the selected policy coincides with LF; the zero-distancing region, where *P* = *V* = 0, is treated separately.

All remaining grid points are split by the sign of Δ*A* = *A*^LF^ − *A*^CO^: Δ*A* < 0 defines Zone 1 and Δ*A* > 0 defines Zone 2.

### Functional derivative decomposition of deviator investment

To quantify how the background population’s distancing reshapes the deviator’s cumulative investment, we use the functional derivative with respect to the background infectious fraction *Ī*, characterized by

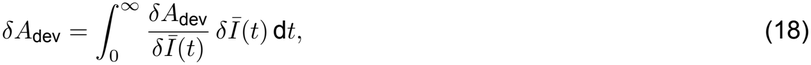

where *δ*(·) denotes the first-order change induced by an admissible perturbation of the population strategy, with *ℛ*_0_, *c*, and the initial conditions held fixed.

Let [*t*_*g*_, *t*_*f*_] denote the deviator’s active interval, and write *q* = *q*_*I*_ − *q*_*S*_. On the active interval, the optimal response *v* = *α*(*qĪ*) satisfies

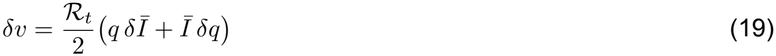

for the hyperbolic transmission function. Differentiating 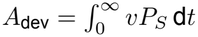 and eliminating *δP*_*S*_ and *δq* using the state and adjoint equations gives the following three-term decomposition (Supplemental Note 5), with each term interpreted below:

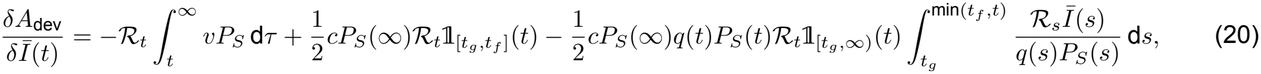

where 1_[*a,b*]_ denotes the indicator function.

#### Interruption relief

The first term captures how prevalence changes cumulative investment through *P*_*S*_, with *v* held fixed. Lower background prevalence allows the deviator to remain susceptible for longer and carry out more of the same plan. The term is nonpositive and vanishes for *t* ≥ *t*_*f*_.

#### Free-riding

The second term comes from the *q δĪ* part of *δv*: lower prevalence reduces the need for distancing with the valuation *q* held fixed. This adjustment acts only on [*t*_*g*_, *t*_*f*_] and is the only nonnegative term, hence the only contribution through which lower prevalence reduces cumulative investment.

#### Futility relief

The third term comes from the *Īδq* part of *δv*, through which later infection risk changes earlier investment by changing its valuation. Lower subsequent prevalence reduces the probability that earlier effort merely postpones infection, but the resulting increase in planned investment also raises expected expenditure. The additional expenditure does not reverse the sign of the avoided infection cost, which motivates calling the full contribution *futility relief* (Supplemental Note 5). The term is nonpositive and acts for *t* > *t*_*g*_, including risk changes after investment ends at *t*_*f*_.

Before the active interval, only interruption relief operates; afterward, only futility relief operates. In each outer window, the functional derivative is a nonpositive constant, so the first-order response depends only on the time-integrated prevalence reduction.

### Response slope and cost sensitivities

We next convert the time-resolved derivative into the scalar response slope used to diagnose complementarity in cumulative investment. For either an LF-type or CO-type background population, the population investment is adjusted by varying 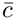, and we refer to *∂A*_dev_/*∂A*_pop_ as the deviator response slope:

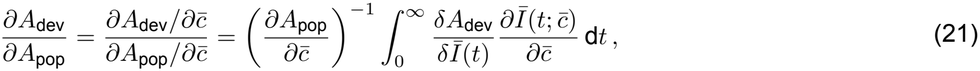

where 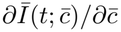 is the derivative of the background infectious trajectory with respect to the background infection cost parameter 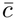 for fixed *ℛ*_0_. Substituting the three terms of Eq. (20) into this integral gives the decomposition of the response slope in Fig 4C and 4D. Restricting the integral in Eq. (21) to *t* > *t*_*f*_ gives the post-distancing component of futility relief in Fig 4D, since only the third term of Eq. (20) survives in this window.

Both 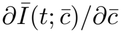 and 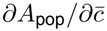 were evaluated numerically. The finite-difference step 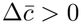 was chosen by requiring the second-order remainder in the perturbed terminal condition for the corresponding background to remain below 10^−10^. Figures S13 and S14 compare the functional-derivative estimate of 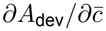 with direct finite-difference recomputation at 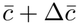, showing close agreement. The cost sensitivities *∂*_*c*_*I*(*t*) and *∂*_*c*_*S*(*t*) in Fig 5 are the same finite-difference derivatives, evaluated along LF and CO trajectories.

### Decomposition of the AO–LF change in private investment

We scale the optimal public investment schedule proportionally, *p*_*η*_(*t*) = *ηp*^AO^(*t*) for 0 ≤ *η* ≤ 1, and write *V*_*η*_ for cumulative private investment in the corresponding Nash equilibrium. We extend the deviator decomposition to simultaneous perturbations of the public schedule and background prevalence. The public schedule changes directly with *η*, and the induced prevalence change is obtained by differentiating the Nash equilibrium equations and boundary conditions with respect to *η* and solving the resulting linear boundary-value problem. Applying both perturbations to the individual response yields the existing three channels plus direct substitution, the contemporaneous displacement of private investment by public investment at fixed prevalence and continuation value. For interruption relief and futility relief, we combine the public and prevalence terms because each pair represents the same intertemporal mechanism. Let *g*_*j*_(*η*) denote the contribution of channel *j* to the local rate of change d*V*_*η*_/d*η*. To decompose the AO–LF difference in cumulative private investment, we integrate each channel’s contribution from LF (*η* = 0) to AO (*η* = 1). This yields four integrated contributions Δ*V*_*j*_ whose sum equals the AO–LF difference

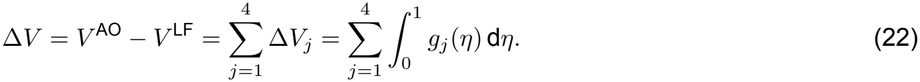

For post-distancing futility, we apply the temporal restriction used in the deviator analysis to both the public-investment and prevalence terms, using the end of private distancing in each equilibrium (Supplemental Note 6).

We compute the channel contributions at two fixed numerical resolutions, using composite Simpson quadrature with 16 and 32 intervals in *x* (*η* = *x*^4^) and a finer equilibrium time discretization at the higher resolution. For Fig 6, we treat |Δ*V* | ≤ 10^−6^ as neutral and rank contributions at the other points in the direction of the sign of Δ*V* . We assign a channel only if it is the unique winner at both resolutions and exceeds 10^−6^ in that direction at each. We classify non-neutral points without an assigned channel as unclassified. This includes points with no contribution above the threshold at either resolution, ties, disagreements between resolutions, and one point at (*ℛ*_0_, *c*) = (12.24, 97.5) where switching-time mesh alignment did not converge at the coarser resolution.

## Use of generative AI

The authors used generative AI tools from OpenAI (GPT-5.5, GPT-6 Astra, and GPT-6.1 Sol) and Anthropic (Claude Opus 4.6, 4.8 and 5.5) to assist with a second review of the proofs in the Supplemental Material, optimization of the BVP solver code, and development of test code in preparation for public release. The authors checked the mathematical arguments and reviewed the code. The results were compared with those from code written by the authors without AI assistance.

## Acknowledgments

We gratefully acknowledge the UNIST Supercomputing Center for the support of computing resources. This work was supported by the National Research Foundation of Korea Grants RS-2023-00263411 and RS-2024-00353098 funded by the Ministry of Science and ICT. The AI tools described in Methods also assisted with improving the clarity and readability of the manuscript and Supporting Information, and with LaTeX formatting. The authors take responsibility for the AI-assisted work and the final content of the manuscript and Supplemental Material.

## Author contributions

**Conceptualization:** WooJoong Kim, Cheol-Min Ghim.

**Formal analysis:** WooJoong Kim, Cheol-Min Ghim.

**Investigation:** WooJoong Kim, Cheol-Min Ghim.

**Funding acquisition:** Cheol-Min Ghim.

**Methodology:** WooJoong Kim, Cheol-Min Ghim.

**Supervision:** Cheol-Min Ghim.

**Writing — original draft:** WooJoong Kim, Cheol-Min Ghim.

